# The Rnf complex is essential for reduced ferredoxin production in *Shewanella oneidensis* MR-1

**DOI:** 10.64898/2026.12.03.771275

**Authors:** Megan C. Gruenberg Cross, Julio Rivera Vazquez, Daniel Amador-Noguez, Michaela A. TerAvest

## Abstract

Rnf is a membrane protein complex found in bacteria that transfers electrons between NAD(H) and ferredoxins and couples its redox reaction to proton or sodium ion translocation across the cell membrane. In the ion motive force-generating direction, Rnf oxidizes ferredoxins for NADH production. Alternatively, in the ion motive force-consuming direction, Rnf generates reduced ferredoxins from NADH. This activity is important to support a variety of pathways, including nitrogen fixation and acetogenic metabolism. In this work, we characterize the role of the Rnf complex in *Shewanella oneidensis*, an organism without nitrogen fixation or acetogenic pathways. We used CRISPRi-based knockdown to disrupt transcription of the *rnf* operon and found that Rnf is essential in *S. oneidensis* during aerobic growth. We used metabolomic analysis to identify pathways impacted by Rnf disruption and found that the methylerythritol phosphate (MEP) and shikimate pathways were most severely impacted. These pathways can plausibly be connected to each other and Rnf by a requirement for FeS cluster proteins, therefore, we propose that in *S. oneidensis*, one of the primary uses of Rnf-derived reduced ferredoxins may be FeS cluster biogenesis by the Isc pathway. Contribution to FeS cluster biogenesis is a previously unknown function of Rnf and could also have implications for its role in nitrogen fixation.

## Introduction

The Rnf complex was first described in *Rhodobacter capsulatus* for its involvement in nitrogen fixation, leading to its moniker Rnf (***R****hodobacter* **n**itrogen **f**ixation).^1,2^ In *R. capsulatus*, the Rnf complex oxidizes NADH and reduces ferredoxin (Fd), and the unfavorable electron transfer is powered by dissipation of the proton- or sodium-motive force across the cell membrane.^1,3^ The low potential reduced ferredoxins (Fd_red_; E^0’^ = -500 to -420 mV) are used by nitrogenase (Nif) to reduce nitrogen to ammonia (**Figure 1a**).^1^

**Figure 1.**
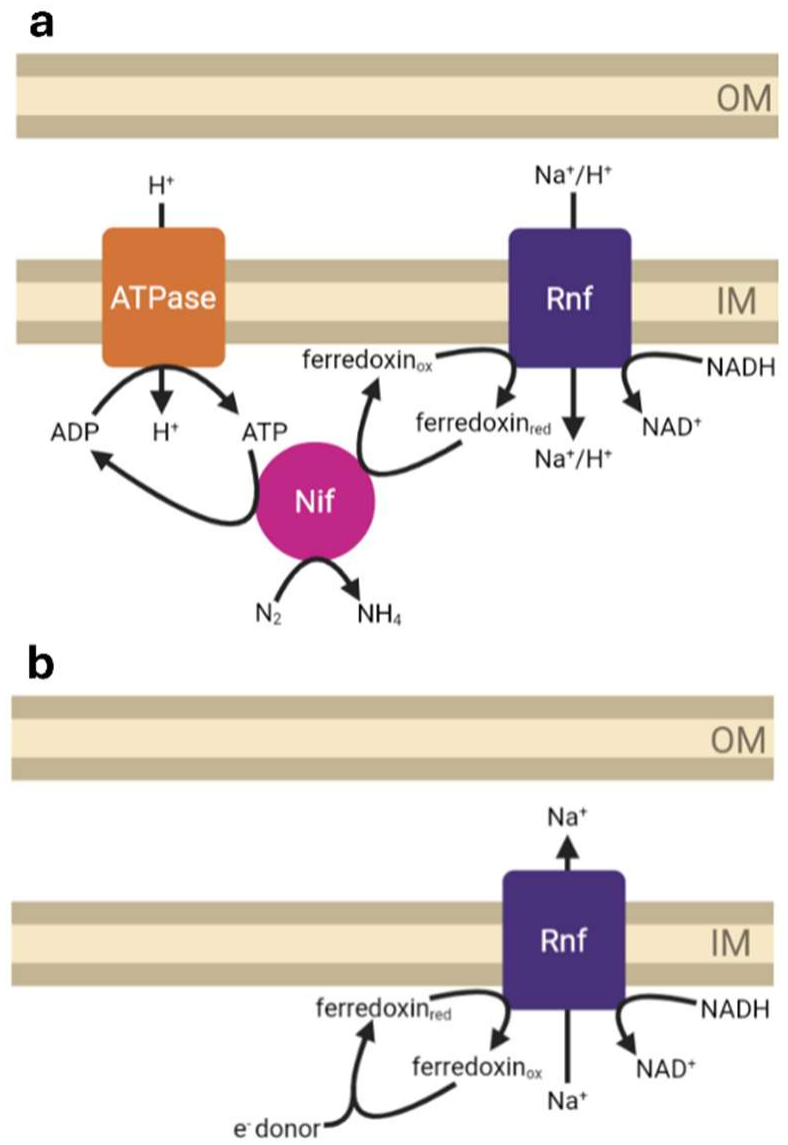
a) In *R. capsulatus*, Rnf generates reduced ferredoxin from NADH using sodium or proton motive force. Reduced ferredoxins are used along with ATP to power nitrogen fixation. b) In *A. woodii*, Rnf oxidizes reduced ferredoxin to pump sodium across the inner membrane. This activity is part of caffeate respiration.

Since its discovery in *R. capsulatus*, Rnf has been found in many other bacteria and some archaea, and many additional roles of Rnf have been discovered.^3^ In acetogenic bacteria, which convert mixtures of H_2_, CO, and CO_2_ into acetate, Rnf primarily functions in the opposite direction as in nitrogen fixation, oxidizing Fd_red_ and generating sodium-motive force (**Figure 1b**).^4^ In these organisms, Fd_red_ is formed by electron bifurcating hydrogenases, CO dehydrogenase, or reactions of the Wood-Ljungdahl pathway.^5^ Electrons are transferred from Fd_red_ to NAD^+^ by Rnf, which pumps Na^+^ to contribute to sodium-motive force that can be used for ATP synthesis and other cellular processes. Also functioning in the Fd_red_-oxidizing direction, Rnf forms part of a simplistic respiratory pathway in *Thermotoga maritima* and recycles Fd_red_ that is generated by an electron-bifurcating enzyme.^6^ In *Prevotella* species, Rnf is used to balance production of Fd_red_ and NADH during propionate fermentation, a role mirroring transhydrogenase.^7^ In *E. coli*, the role of Rnf is proposed to be regulatory, with Rnf serving as a reducing system for the SoxR oxidative stress sensor.^8^ In some other organisms, importance of Rnf has been determined but the specific role in metabolism remains unclear. For example, Rnf disruption dramatically reduces growth and pathogenicity of *Fusobacterium nucleatum,* but a specific metabolic role has not been determined.^9^

In organisms in which the role of Rnf remains unknown, operon structure can provide some clues. A variation found in many organisms (but not in most nitrogen fixers or acetogens) is the inclusion of *nth*, a gene encoding endonuclease III, as the terminal gene in the *rnf* operon.^10,11^ Nth releases damaged pyrimidines from DNA by *N*-glycosylase activity, suggesting a connection between Rnf and DNA repair. Nth does not require Fd for its function, however, Nth does contain an FeS cluster, and the FeS cluster biosynthesis and repair protein IscS (cysteine desulfurase) requires Fd_red_ as an electron donor for FeS cluster assembly.^12,13^ *rnf* operons containing *nth* appear to have a function other than nitrogen fixation, given that the nitrogen fixer *Azotobacter vinelandii* has two *rnf* operons, one with and one without *nth*.^14^ While the *A. vinelandii* operon without *nth* is co-expressed with nitrogenase, the other *rnf* operon is constitutively expressed and was also important for growth with ammonium as a nitrogen source, suggesting that it has a role beyond nitrogen fixation. Deletion of the *rnf* operon with *nth* also decreased FeS cluster occupancy in the nitrogenase subunit NifH and activity of aconitase (also an FeS cluster protein).^14^ This result has led some to speculate that the role of Rnf is in FeS cluster formation rather than direct production of Fd_red_ as an electron donor.^15^ There is a plausible role of Rnf in FeS cluster biogenesis because some FeS cluster biogenesis pathways, such as the common Isc pathway, require Fd_red_ as an electron donor to reduce sulfur.^16^

*Shewanella oneidensis* is a heterotrophic, facultative anaerobe, with the capability to respire extracellular electron acceptors using a process called extracellular electron transfer.^17–19^ This organism can respire a diverse set of terminal electron acceptors such as nitrate, dimethyl sulfoxide, iron oxides, and electrodes.^20–23^ Its respiratory flexibility is the result of a branched electron transport chain that has been the subject of many studies.^24–27^ As such, the electron transfer pathways of *S. oneidensis* are well understood, which makes it a good host to study the wider role of Rnf in electron transfer. Additionally, *S. oneidensis* does not have a SoxRS system, cannot fix nitrogen, and is not acetogenic, so its Rnf likely does not have any of the previously known functions. This poises *S. oneidensis* as a promising host to elucidate the broader role of Rnf. In this work, we examine the function of Rnf in *S. oneidensis* and identify a possible role in formation of FeS clusters by the Isc pathway.

## Materials and Methods

### Strains and plasmids

Strains and plasmids used in this study are listed in **Table 1**. Single guide RNA (sgRNA) encoding sequences in the CRISPRi knockdown vector pJMP2846, also carrying dCas9, were prepared to target *rnfA*, *iscS*, or *nth* using previously described methods.^28,29^ Assembled CRISPRi vectors were inserted into *S. oneidensis* MR-1 using a Tn7-based triparental conjugation method.^29^ The donor strains were 2,6-diaminopimelic acid (DAP)-auxotroph *E. coli* WM3064 carrying the assembled CRISPRi vector and DAP-auxotroph *E. coli* WM3064 pJMP2644 carrying a transposase. After a mating period of 8 hours on LB agar plates supplemented with 0.3 mM DAP, selection was performed on LB agar plates supplemented with 50 μg ml^-1^ kanamycin in the absence of DAP. *S. oneidensis* colonies were screened for correct sgRNA insertion with the sgRNA_check and appropriate sgRNA reverse primers (**Table 2**).

**Table 1.** Strains and plasmids used in this study.

|  | Description | Reference |
|---|---|---|
| *Strains* |  |  |
| *S. oneidensis* MR-1 | WT *S. oneidensis* | <sup>30</sup> |
| Non-targeting knockdown | WT *S. oneidensis* harboring pJMP2846 | This study |
| *rnf* operon knockdown | WT *S. oneidensis* harboring pJMP2846-rnf-88 | This study |
| *iscS* knockdown | WT *S. oneidensis* harboring pJMP2846-iscS-111 | This study |
| *nth* knockdown | WT *S. oneidensis* harboring pJMP2846-nth-141 | This study |
| *E. coli* WM3064 | Conjugal transfer donor strain, DAP auxotroph | <sup>31</sup> |
| *Plasmids* |  |  |
| pJMP2846 | Non-targeting CRISPRi vector with dCas9 and sgRNA under control of an IPTG-inducible promoter, kanamycin resistance | <sup>29</sup> |
| pJMP2846-rnf-88 | pJMP2846 with non-targeting sgRNA replaced with *rnfA*-targeting sgRNA, kanamycin resistance | This study |
| pJMP2846-iscS-111 | pJMP2846 with non-targeting sgRNA replaced with *iscS*-targeting sgRNA, kanamycin resistance | This study |
| pJMP2846-nth-141 | pJMP2846 with non-targeting sgRNA replaced with *nth*-targeting sgRNA, kanamycin resistance | This study |
| pJMP2644 | Contains transposase for triparental conjugation, ampicillin resistance | <sup>29</sup> |

**Table 2.**
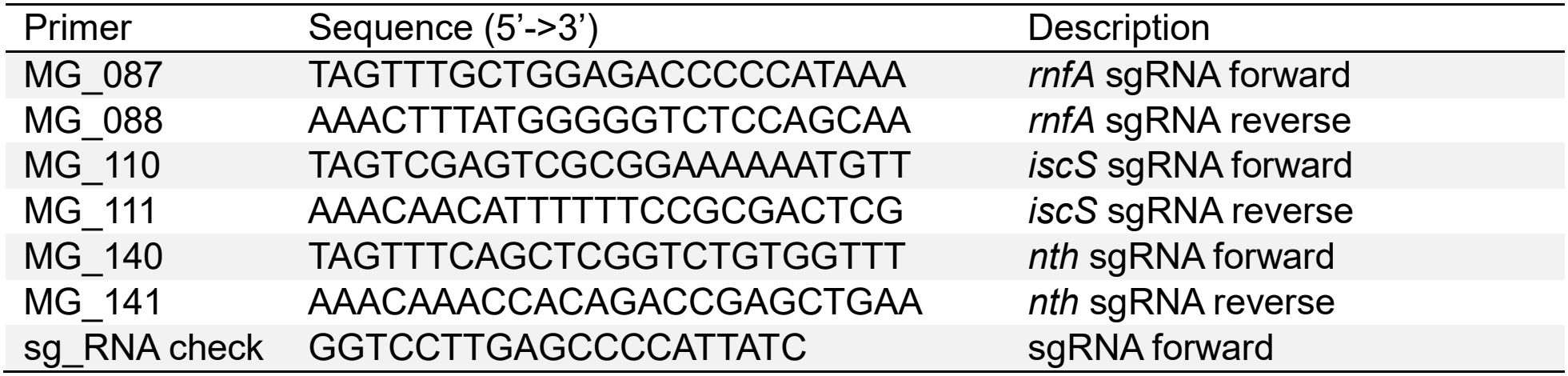
Primers used in this study.

### Culturing

Knockdown strains were precultured in 2 ml lysogeny broth (LB) supplemented with 50 μg ml^-1^ kanamycin overnight at 30°C with shaking at 250 rpm. The pre-cultures were washed three times and resuspended in basal M5 medium (1.29 mM K_2_HPO_4_, 1.65 mM KH_2_PO_4_, 7.87 mM NaCl, 1.70 mM NH_4_SO_4_, 475 μM MgSO_4_·7H_2_O, 0.1 g l^-1^ casamino acids, 10 mM HEPES, pH 7.2). Washed cells were used to inoculate minimal medium cultures to an initial OD_600_ of 0.02 unless otherwise specified. Minimal lactate medium was composed of M5 basal medium supplemented with Wolfe’s mineral solution, Wolfe’s vitamin solution without riboflavin, and 20 mM D,L-lactate. The inducer, isopropyl β-D-1-thiogalactopyranoside (IPTG), was added to cultures at the specified concentrations. Where specified, thioflavin T (ThT) and/or carbonyl cyanide m-chlorophenyl hydrazone (CCCP) were added to cultures at working concentrations of 10 μM. Culture volumes are specified for each experiment and were conducted at 30°C with shaking at 250 - 275 rpm. ThT was excited at 412 nm and fluorescence was monitored at 490 nm. Fluorescence intensity is reported as the ThT fluorescence normalized to OD_600_.

### Colony forming units

Cell viability was determined by plating 3 μl spots of washed and serially diluted pre-cultures (prepared as described above) onto LB agar plates supplemented with 50 μg ml^-1^ kanamycin and the specified amount of IPTG. Plates were incubated at 30°C for ∼16 hours. Colonies were counted from dilutions that produced well-separated colonies within the 3 µl spot.

### Metabolomic analysis

The *rnf* operon, *iscS*, and non-targeting knockdown strains were pre-cultured in 5 ml LB supplemented with 50 μg ml^-1^ kanamycin overnight at 30°C with shaking at 250 rpm. The precultures were washed three times with M5, cell pellets were resuspended in M5, and OD_600_ was measured. Washed precultures were inoculated into three 250-ml flasks containing 50 ml minimal lactate medium supplemented with 50 μg ml^-1^ kanamycin and three 250-ml flasks containing 50 ml minimal lactate medium supplemented with 50 μg ml^-1^ kanamycin and 10 mM IPTG to an initial OD_600_ of 0.035. The cultures were incubated at 30°C with shaking at 250 rpm for 12 hours. Inoculation of cultures was staggered over the course of an hour, and metabolites were extracted after 12 h of culturing in the same order the cultures were inoculated. This staggering of inoculation and extraction ensured metabolites were extracted as close to the same total cultivation time for each sample as possible. Extraction was performed as previously described.^32^ Briefly, 5 ml of each culture was harvested via vacuum filtration onto a 0.2 μm nylon membrane filter, and cells were resuspended in ice-cold HPLC-grade extraction solvent (20:20:10 acetonitrile:methanol:H_2_O). Samples were centrifuged at 16,1000 rpm for 10 minutes, and 180 μl of supernatant was dried under a nitrogen stream. LC-MS and metabolomics data analysis was performed as previously described.^32^ Metabolite concentrations are expressed as log_2_ fold changes relative to the uninduced control, based on three biological replicates. Data are shown as mean ± standard deviation.

### Data analysis

Data were analyzed using R version 4.3.1 and packages ggplot2 3.4.2, dplyr 1.1.2, viridis 0.6.4, grid 4.3.1, and gridExtra 2.3.^33–38^

## Results

To investigate the role of Rnf in *S. oneidensis*, we characterized the growth of *rnf* and *iscS* CRISPRi knockdown strains. We utilized a knockdown approach rather than a knockout approach because IscS is essential, and transposon insertion library screening in *S. oneidensis* suggested that Rnf is also essential.^39,40^ Therefore, we created IPTG-inducible CRISPRi knockdown strains using Mobile-CRISPRi.^29^ We generated a strain to knock down the entire *rnf* operon including *nth*, a second to knock down only *nth*, and a third to knock down *iscS*. To determine fitness, we plated the knockdown and control strains onto LB agar plates supplemented with kanamycin and a range of IPTG concentrations. We also included strains targeting an essential gene (*rpoC*) and a non-essential gene (*ccmF*) as controls. Colony forming units were calculated to determine fitness for each condition. The *rnf* and *iscS* knockdown strains displayed similar decreases in fitness as the essential gene control with increased IPTG concentrations, whereas IPTG had no effect on the *nth*-only knockdown and non-essential control (**Figure 2a**). This result confirmed that Rnf is essential in *S. oneidensis*. Once essentiality of *nth* and *iscS* were established by CFU per ml counts using essential and non-essential gene controls, a non-targeting strain harboring the empty expression vector (i.e., no sgRNA present) was used as a control for subsequent experiments to avoid introducing unintended metabolic consequences of disrupting genes unrelated to our system of interest. Similar results to the CFU per ml analysis were observed during growth in liquid minimal lactate medium when using the non-targeting strain and uninduced knockdown strains as controls (**Figure 2b**). Uninduced knockdown strains display similar growth patterns as the non-targeting control. Induced *nth* and *iscS* knockdowns show similar growth impairments. The minimal impact of the *nth* knockdown on cell viability suggests that Nth is not essential in *S. oneidensis*. We confirmed non-essentiality by deleting *nth* from the *S. oneidensis* genome. The deletion had little impact on growth in rich or minimal media (**Figure S1**). Essentiality of *rnf* and *iscS* were further enforced by repeated failure to delete the *rnf* operon, *rnfC*, or *iscS* from the genome.

**Figure 2.**
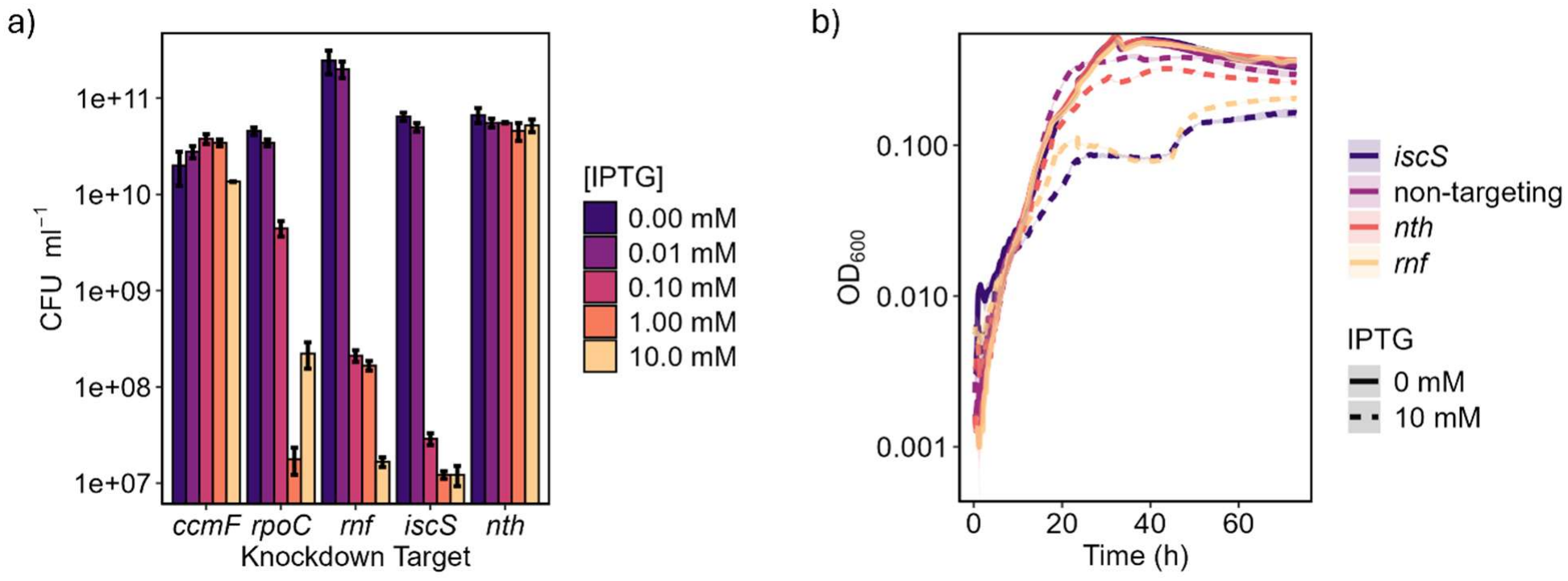
a) Colony forming units of knockdown strains plated into LB with increasing concentrations of knockdown inducer IPTG. b) Growth curves of the induced and uninduced non-targeting, rnf operon, iscS, and nth knockdown strains in 200 µl of minimal lactate medium in a 96-well plate.

To further characterize the impact of *rnf* knockdown, we optimized growth in liquid medium. Because the CRISPRi system interferes with transcription, target protein levels only decrease once the system is induced and the existing protein is diluted out by cell division. As a result, the severity of the knockdown effect is dependent on the number of doublings that occur in the culture. Inoculation to a lower starting density (OD_600_) results in a greater knockdown effect because more doublings occur. In 50 ml minimal lactate medium, the induced *rnf* operon knockdown strain displays a 69 ± 3.1%, 38 ± 5.1%, and 8.7 ± 7.9% decrease in maximal OD_600_ compared to the uninduced controls when inoculated to an initial OD_600_ of 0.005, 0.02, and 0.05, respectively (**Figure S2, Table S1**). Based on this observation, the knockdown strains were routinely cultivated by inoculating an initial OD_600_ of 0.02 to ensure an adequate balance between knockdown effect and biomass production for downstream analysis.

To determine the direction of Rnf activity, we cultivated the uninduced and induced knockdown strains in minimal lactate medium with Thioflavin T (ThT). ThT is a cationic indicator dye, and its fluorescence intensity is directly correlated with membrane potential in *S. oneidensis*.^41,42^ Because Rnf either contributes to or depletes ion motive force depending on the reaction direction, membrane potential is an indicator of Rnf directionality under these conditions. The induced *rnf* and *iscS* knockdown strains displayed greater ThT fluorescence intensity than the *rnf* and *iscS* uninduced controls and the induced non-targeting control (**Figure 3**). These results indicate that the knockdown strains exhibit higher membrane potential, suggesting that Rnf uses ion motive force to power Fd reduction under these conditions. The similar effect observed in the *iscS* knockdown suggests that Rnf and IscS are associated with the same pathway because IscS does not utilize ion motive force directly. Because Nth activity also does not interface with ion motive force, the similar ThT fluorescence between the induced *nth* knockdown and the controls is expected and demonstrates that the knockdown machinery itself is not responsible for the membrane potential changes observed in the *rnf* and *iscS* knockdown strains.

**Figure 3.**
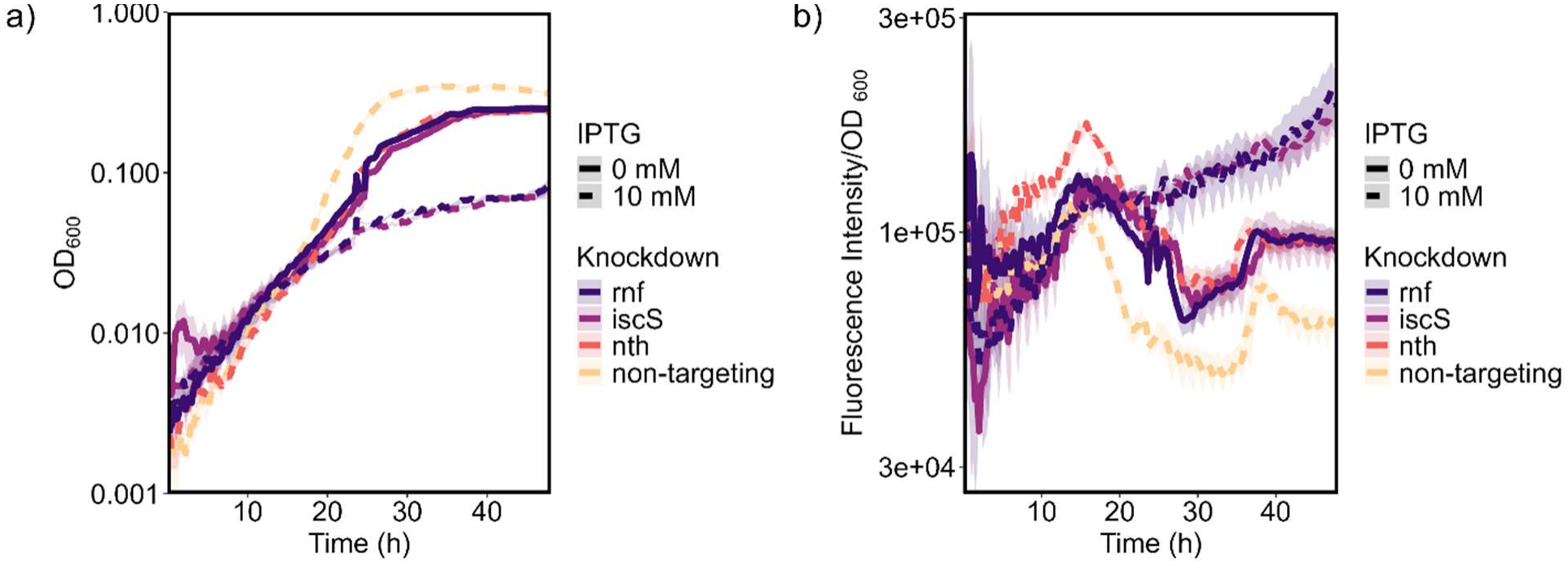
a) Growth curves and b) OD_600_-corrected ThT fluorescence of uninduced and induced non-targeting, *rnf*, and *iscS* knockdown strains in 200 μl of minimal lactate medium with 10 μM ThT in a 96-well plate.

Our results suggest that Rnf dissipates ion motive force while generating Fd_red_ in *S. oneidensis.* To determine which pathways might use the Fd_red_, we conducted metabolomic analysis on the induced and uninduced non-targeting, *rnf* operon, and *iscS* knockdown strains. The induced and uninduced knockdown strains were inoculated to an initial OD_600_ of 0.035 in 50 ml of minimal lactate medium supplemented with kanamycin and grown to mid-log phase. A higher initial OD_600_ was used in this experiment than others to generate enough biomass for metabolites to be detected. To account for the differences in growth phenotypes of the induced knockdown strains, the metabolites were extracted after the same culturing time (12 hours) and as close to mid-log phase as possible. The metabolite concentrations from three biological replicates were analyzed by LC-MS (**Table S2**).

The most accumulated metabolite in both the induced *rnf* and *iscS* knockdown strains compared to the non-targeting control was 2-*C*-methyl-D-erythritol-2,4-cyclophosphate (cMEPP). The induced *rnf* operon and *iscS* knockdown strains displayed a significant accumulation of cMEPP over the non-targeting control, with log_2_-fold increases of 6.51 ± 0.18 (p < 0.001) and 6.40 ± 0.23 (p < 0.001), respectively. cMEPP is an intermediate of the MEP pathway and is the substrate for 4-hydroxy-3-methylbut-2-en-1-yl diphosphate synthase (IspG). Notably, IspG requires Fd_red_ as a cofactor in the reduction of cMEPP, as does IspH, which catalyzes the next step in the pathway (**Figure 4a**). Two other MEP pathway metabolites upstream of IspG also accumulated in the *rnf* knockdown; 4-diphosphocytidyl-2-C-methyl-D-erythritol-2-phosphate (CDP-MEP) accumulated with a log_2_ fold increase of 1.19 ± 0.16 (*rnf* operon, p < 0.05), and methylerythritol cytidyl diphosphate (CDP-ME) accumulated with a log_2_ fold increases of 0.86 ± 0.21 (*rnf* operon, p < 0.05). Accumulation of MEP pathway intermediates, particularly cMEPP, in the *rnf* and *iscS* knockdown strains is consistent with a bottleneck at the IspG-catalyzed step. Because IspG requires both reduced ferredoxin and an Fe-S cluster cofactor, these results may reflect limitations in electron transfer, impaired FeS cluster assembly, or a combination of these effects. Because Rnf contains FeS clusters,^43^ MEP metabolite accumulation in the *iscS* knockdown strain is also consistent with disruption of the Fe-S cluster-dependent pathway. The second most accumulated metabolite in both the *rnf* and *iscS* knockdown strains was shikimate 3-phosphate (log_2_ fold increases of 4.78 ± 0.23 (p < 0.001) and 4.83 ± 0.26 (p < 0.001), respectively), an intermediate in the shikimate pathway for aromatic amino acid metabolism (**Figure 4b**).

**Figure 4.**
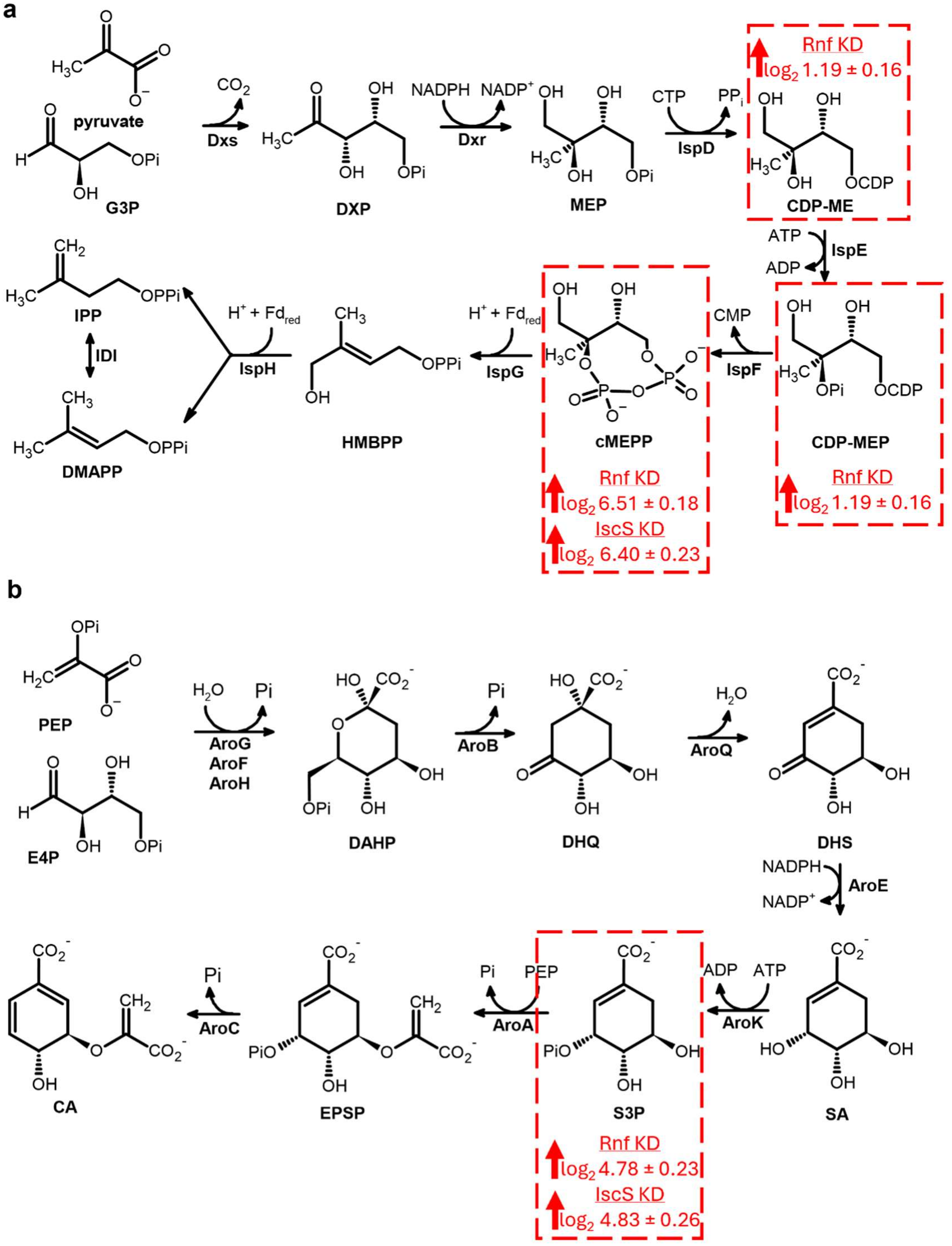
a) The MEP pathway for biosynthesis of isoprenoid precursors isopentyl diphosphate (IPP) and dimethylallyl diphosphate (DMAPP) from pyruvate and glycerol-3-phosphate (G3P). b) The shikimate pathway for biosynthesis of aromatic amino acid and vitamin precursor chorismate from phosphoenolpyruvate (PEP) and D-erythrose-4-phosphate. Abbreviations: DXP, 1-deoxy-D-xylylose-5-phosphate; MEP, 2-*C*-methyl-D-erythritol-4-phosphate; CDP-ME, methylerythritol cytidyl diphosphate; CDP-MEP, 4-diphosphocytidyl-2-*C*-methyl-D-erythritol-2-phosphate; cMEPP, 2-*C*-methyl-D-erythritol-2,4-cyclodiphosphate; HMBPP, 4-hydroxy-3-methyl-butenyl-1-diphosphate; CTP, cytidine 5’-triphosphate; CDP, cytidine 5’-diphosphate; CMP, cytidine 5’-phosphate; Pi, inorganic phosphate; PPi, diphosphate; Fd_red_, reduced ferredoxin; DAHP, 3-deoxy-D-arabinoheptulosonate-7-phosphate, DHQ, 3-dehydroquinate; DHS, 3-dehydroshikimate; S3P, shikimate-3-phosphate; EPSP, 5-enolpyruvylshikimate-3-phosphate; CA, chorismate.

## Discussion

In this work, we explored the function of Rnf in *S. oneidensis*, an organism that does not require any of the previously described functions of Rnf (e.g., nitrogen fixation, acetogenic metabolism, SoxR reduction). Our results suggest that in *S. oneidensis*, Rnf uses ion motive force to drive Fd reduction with NADH as the electron donor. The reduced Fd may contribute to several different pathways, including the MEP pathway and FeS cluster biogenesis. It is possible that Rnf directly supports FeS cluster biogenesis by the Isc pathway and that all other changes observed in the Rnf knockdown strain are driven by a lack of FeS cluster biosynthesis. We found that the *rnf* operon knockdown phenotype resembled the *iscS* knockdown phenotype, and that their metabolomic profiles were similar. Because Isc is the only FeS cluster biosynthesis pathway in *S. oneidensis*, the metabolomic profile of the *iscS* knockdown strain represents a profile of a lack of FeS cluster synthesis.

The largest metabolomic changes in the knockdown strains were in the MEP pathway, specifically, we observed accumulation of cMEPP, the substrate for IspG, in both the *rnf* and *iscS* knockdown strains. IspG contains an FeS cluster and requires Fd_red_ as a substrate (and Fd also contains an FeS cluster), giving this reaction several possible connections to Rnf and the Isc pathway. It is possible that *rnf* knockdown only impacts IspG through a lack of Fd_red_, that it reduces maturation by impacting the Isc pathway, or that it impacts both (**Figure 5**). The second most prominent feature in the metabolomic results is the accumulation of shikimate 3-P, an intermediate of the shikimate pathway for aromatic amino acid synthesis. Initially, it appears that the shikimate pathway has no clear connection to Fds or FeS proteins. However, it was recently determined that prephenate, the product of a subsequent chorismate mutase-catalyzed step after the shikimate pathway, is a substrate for tRNA modifications in *E. coli*, *Bacillus subtilis*, *Pseudomonas aeruginosa* and *Salmonella typhimurium.*^44–46^ Intriguingly, one study found that Rnf disruption blocked some tRNA modifications, further suggesting a connection between the shikimate pathway, Rnf, and tRNA modifications. In *E. coli,* an FeS cluster protein (YegQ) and a ferredoxin (YfhL) contribute to one of the prephenate-dependent tRNA modifications.^47^ We have identified homologs of both proteins in *S. oneidensis* (encoded by SO_1252 and SO_1251, respectively). Although shikimate 3-P is not the direct substrate of YegQ, we hypothesize that if YegQ and/or YfhL are non-functional during *rnf* knockdown due to a lack of FeS cluster biosynthesis, slight accumulation of prephenate could cause regulatory changes in the shikimate pathway that lead to shikimate 3-P accumulation, given that the shikimate pathway is regulated by a complex network of allosteric interactions.^48–50^

**Figure 5.**
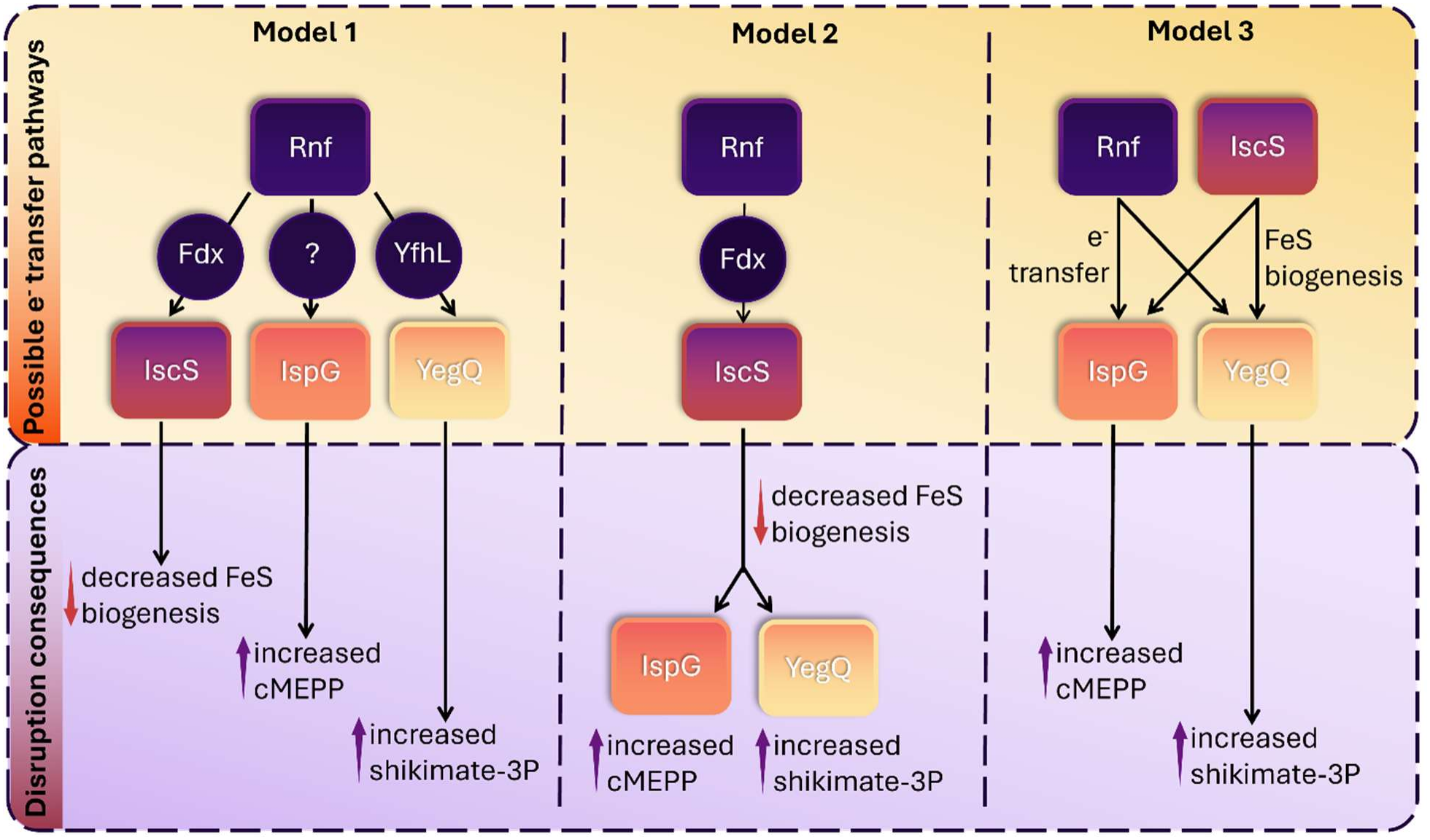
Possible models of Rnf function in *S. oneidensis* based on the results of this study.

We propose three possible models that could explain the metabolomic profiles we observed. First, Rnf may reduce several cellular ferredoxins, including Fdx for the Isc pathway, YfhL for the shikimate pathway-dependent tRNA modifications, and an unknown ferredoxin for the MEP pathway (**Figure 5, Model 1**). Alternatively, Rnf may reduce only Fdx, and all metabolomic changes we observed could be due to the lack of FeS cluster biogenesis (**Figure 5, Model 2**). Lastly, it is possible that the Isc pathway and Rnf are independently needed for the functioning of the MEP and tRNA modification pathways, but there is no direct interaction between the two (**Figure 5, Model 3**).

Interestingly, Rnf is not essential in other gammaproteobacteria, such as *E. coli* and *P. aeruginosa*.^51–53^ This difference in essentiality of Rnf between *E. coli* and *S. oneidensis* may be due to the presence of another FeS cluster biosynthesis system in *E. coli*, the sulfur mobilization (Suf) system. While the Isc proteins are primarily responsible for FeS cluster biosynthesis, the Suf system also contributes, especially under conditions of iron limitation or oxidative stress.^54^ One important difference between the Suf and Isc systems is the electron donor for iron reduction. The Isc system requires Fd_red_ while the Suf system uses FADH_2_.^12,13,55,56^ Therefore, the non-essentiality of Rnf in *E. coli* could be due to a ferredoxin-independent FeS cluster biosynthesis alternative which is not present in *S. oneidensis*. This is corroborated by the observation that deletion of the Isc system or the Suf system in *E. coli* allows FeS cluster formation,^57,58^ while simultaneous deletion of both the Isc and Suf systems results in a strain which is incapable of FeS cluster biosynthesis.^59^ Interestingly, loss of IspG and IspH function appear to be the main restrictor of growth without FeS cluster formation.^60,61^ Expression of an alternative FeS-free isoprenoid precursor biosynthesis pathway restores growth of *E. coli* without the Isc and Suf systems.^60^ The absence of a Suf system in *S. oneidensis* further points to the relationship between Rnf and FeS cluster biosynthesis and repair.

Future work is needed to differentiate between the models of Rnf function proposed above. The impact of Rnf on FeS cluster formation could possibly be determined by complementing the Rnf knockdown with another FeS cluster biosynthesis pathway or measuring FeS cluster formation in the knockdown strain. The connection between Rnf and tRNA modifications could similarly be confirmed by monitoring tRNA modification levels. If confirmed, the role of Rnf in FeS cluster biosynthesis would represent a previously unknown role for this complex and also raise the question of whether Rnf also impacts nitrogenase maturation in nitrogen-fixing bacteria. Overall, the Rnf of *S. oneidensis* provides a very interesting platform for studying previously unknown functions of Rnf.

## Acknowledgements

This material is based partially upon work at the Great Lakes Bioenergy Research Center supported by the U.S. Department of Energy, Office of Science, Biological and Environmental Research under Award Number DE-SC0018409. This work was also supported by a 2018 Beckman Young Investigator Award to MT. We thank Drs. Jason Peters and Amy Banta for providing strains, plasmids, and protocols for the CRISPRi work.

